# Salt and Alcohol are all you need: Extracting Polysaccharide-Free Intact Genomic DNA from *Clostridioides difficile*

**DOI:** 10.64898/2026.12.24.776642

**Authors:** Beth Bennett

## Abstract

Genetic and molecular investigations into *Clostridioides difficile* are frequently hindered by the organism’s recalcitrant, peptidoglycan cell wall and water-soluble polysaccharides. These polysaccharides can co-purify with DNA and obstruct successful PCR amplification of long amplicons, causing significant failures or heavily impeding multiple procedures such as mutant construction, sequencing, and strain validation. Currently available protocols and some manufacturer’s kits do not reliably remove polysaccharides and often rely on hazardous chemicals or lengthy sequential incubations with two enzymes. The work presented here utilizes a high-salt approach that is simple, fast, and eliminates the use of toxic phenol/chloroform, CTAB, proteinase K, and expensive manufacturer’s kits. It yields intact, high-molecular-weight genomic DNA and achieves near 100% amplification success for large genomic targets (>2.5 kb). Oxford Nanopore sequencing of DNA extracted via this method successfully produced a complete 4.29 Mb single chromosomal contig with 99.8% completeness and 0.37% contamination. By preventing polysaccharide co-purification and resolving chronic PCR failure, this new method addresses a critical need within the *C. difficile* community that is potentially applicable to other difficult-to-lyse, polysaccharide-rich organisms.

## 1 Introduction

*Clostridioides difficile* is a Gram-positive, spore-forming anaerobic pathogen and the leading cause of antibiotic-associated diarrhea and pseudomembranous colitis. It is responsible for approximately 500,000 infections, 30,000 deaths, and $6 billion in annual U.S. healthcare costs (Guh et al., 2020). Recurrent *C. difficile* infection (rCDI) remains a major clinical challenge, with recurrence rates of 20–30% after initial treatment (Tsigrelis, 2020) while additional emerging evidence links rCDI to increased risk of colorectal cancer (Drewes et al., 2022; Rifkin et al., 2026). The pathogen’s ability to persist in the gut and healthcare environments is driven by highly resistant spores, biofilm formation, and toxin production.

To meet the need for improved treatments or a cure for CDI, investigations into *C. difficile* biology and the development of new therapies at the bench depend on routine PCR and clean, intact genomic DNA (gDNA). However, *C. difficile*’s cell wall contains thick peptidoglycan that resists heat and detergent-based lysis (Marmur, 1961), as well as three cell-wall-associated polysaccharides - water-soluble PS-I, PS-II, and phenol-soluble PS-III (Anwar & Vedantam, 2022). Water-soluble polysaccharides readily co-purify with DNA during standard extraction procedures and are known inhibitors of multiple enzymatic reactions that can bind directly to DNA polymerases or interact with template DNA and primers (Hedman et al., 2013; Monteiro et al., 1997; Oishi et al., 1990; Shioda & Murakami-Murofushi, 1987). Polysaccharide contamination has been a long-standing issue widely recognized among the plant, food, environmental, and clinical sciences (Aljanabi, 1997; Fang et al., 1992; Murray & Thompson, 1980; Wilson, 1997) for which multiple methods over the past few decades have been developed, mainly using cetyltrimethylammonium bromide (CTAB) and various salts. However, polysaccharide co-purification with DNA among the bacterial sciences has, for the most part, escaped widespread acknowledgement even though evidence exists since at least the 1940’s whereby several renowned scientists used different salts in the presence of alcohol to selectively precipitate DNA while leaving polysaccharides in solution in several Gram-positive and Gram-negative species (Avery et al., 1944; Dutta et al., 1953; Marmur, 1961)

Also worth noting, peptidoglycan is a large polysaccharide composed of alternating N-acetylglucosamine (NAG) and N-acetylmuramic acid (NAM) residues, with an oligopeptide chain attached to NAM that facilitates cross-linking for each linear polysaccharide (Kirk et al., 2017; Oatley et al., 2020). Although it presents as an insoluble sacculus, after lysozyme or mutanolysin treatment, the fragments become soluble (Schaub & Dillard, 2017). Thus, given the varying nature of the different types of polysaccharides that co-purify with DNA and inhibit enzymatic reactions in plants and fungi (Huang et al., 2018; Pasrija & Kumari, 2025), it is plausible that those glycopeptides might add to the inhibitor load although this has not been tested. As a result of polysaccharide interference, nearly every stage of genetic work in *C. difficile* is affected, producing chronic failures or unnecessary delays when confirming new strains, generating knockouts or knockdowns to determine virulence mechanisms, or verifying gene essentiality for the design of novel therapies.

Published methods and some manufacturer’s kits (even those marketed for Gram-positives) do not reliably remove this barrier. Manufacturer’s kits are also expensive and rely on proprietary formulas, while published protocols often require toxic phenol/chloroform (Bouillaut et al., 2011) or CTAB (Wilson, 2001), or sequential incubations with proteinase K and lysozyme that lengthen protocol duration. The work presented here demonstrates the unresolved challenge of preventing polysaccharide co-purification by providing results from other kits and methods and then details a new genomic DNA extraction method using a high-salt approach. This method successfully prevented polysaccharide co-purification with DNA, restored PCR functionality for large amplicons, produced intact high-molecular weight (HMW) DNA ideal for Oxford Nanopore sequencing and genetic work, and relieved persistent workflow obstructions without using CTAB, phenol/chloroform, or proteinase K.

## 2 Materials and Methods

### Bacterial growth conditions

All bacterial strains used in this study are listed in Appendix 1. *C. difficile* strains R20291 and 630Δ*erm* were cultured overnight in a Coy anaerobic chamber (Coy Laboratory) in an oxygen-free atmosphere composed of 10% CO_2_, 5% H_2_, and 85% N_2_ at 37°C in brain heart infusion (BHI) medium supplemented with yeast extract (BHIS). The next day, cultures were diluted into 10 mL of BHIS to an OD_600_ of ∼0.2 and grown to log phase as we have found that log-phase culture rather than stationary phase yields higher quantities of intact, HMW gDNA. These conditions were used for all subsequent gDNA extractions in this work.

#### 2.1 Genomic DNA extraction for other methods and kits

The manufacturer’s instructions for the QIAamp DNA Mini Kit (QIAGEN; Cat. #51304), and the Thermo Fisher Scientific GeneJET Genomic DNA Purification Kit (Cat. #K0721) Gram-positive instructions were followed without modifications. Likewise, instructions provided by Wilson’s (2001) CTAB method and Bouillaut et al. (2011) were followed to extract gDNA from *C. difficile* 630Δ*erm*.

#### 2.2 Genomic DNA extraction for the high-salt method in this work

##### Reagent Preparation

<u>Lysis Buffer</u>, <u>Protein & Debris Removal Solution</u>, and <u>TE Storage</u> <u>Buffer</u> were prepared prior to gDNA extraction. For a final volume of 50 mL of Lysis Buffer, 5 mL of 0.5 M EDTA pH 8.0 (Fisher Scientific, Cat. # BP120-500), 2.5 mL of 20% SDS (Fisher Scientific, Cat. # PI28364), and 2.5mL of 1 M Tris-HCl (Fisher Scientific, Cat. # BP154-1) pH 8.0 were added to a nuclease-free 50 mL conical tube. Nuclease-free water (NFW) was added up to a final volume of 50 mL and then mixed on a tube rotisserie at room temperature. EDTA inhibits endonucleases by chelating metal ions such as Mg^2+^ which are required for their activity (Sambrook & Russell, 2001, p. 572). It was chosen instead of proteinase K as it provides a faster chemically-based approach compared to extended incubation times with an enzyme, and is compatible with lysozyme and RNase A used in subsequent steps (Marmur, 1961; Sambrook & Russell, 2001, p. 611). Final concentrations achieved were 50 mM, 1%, and 50 mM, respectively. The lysis solution was then filter sterilized with a 0.22 µm syringe filter and stored at room temperature.

For the Protein & Debris Removal Solution, the solution was made with constant stirring at room temperature. ∼25-35 mL NFW was added, then 28.9 g of ammonium acetate (Fisher Scientific, Cat. # A637-500) was added and allowed to dissolve (final concentration was 7.5 M). Additional NFW water was added until a final volume of 50 mL was reached. The solution was filter sterilized with a 0.22 µm filter and stored at 4°C in a nuclease-free 50 mL conical tube. Ammonium acetate is one of many salts in the Hofmeister series that is commonly used for protein precipitation (He & Ewing, 2023; Mazzini & Craig, 2017). Salt at high concentrations has also been proven to be sufficient for protein and cellular debris removal while leaving DNA in solution, thereby providing evidence that phenol/chloroform is expendable for this step (Crouse & Amorese, 1987; Miller et al., 1988). However, the particular choice of ammonium acetate over other salts such as sodium chloride or ammonium sulfate relied on technical notes (“DNA & RNA Precipitation Solutions,” 2018) and standard references (Sambrook & Russell, 2001, p. 473, 2007) that note its ability to selectively purify DNA from agarose gels (a polysaccharide) in the presence of alcohol.

Lastly, 10 mL of a TE Storage Buffer was made by adding 0.1 mL of 1 M Tris-HCl pH 8.0, 0.5 M EDTA pH 8.0, and then addition of NFW up to 10 mL. Final concentrations were 10 mM and 1 mM, respectively. Reagents were mixed by vortexing and the solution of was filter sterilized with a 0.22 µm syringe filter and stored at room temperature in 15 ml conical nuclease-free tube.

##### Sample Preparation and Lysis

Ten 1 mL aliquots of log phase culture from each genotype were transferred to 1.5 ml microcentrifuge tubes and centrifuged at 12,000 x g for 2 minutes. Supernatant was aspirated, then cells were resuspended in 500 µL of 50 mM EDTA pH 8.0 by pipetting up and down until well mixed. Lysozyme (10 mg/mL) was then added at 140 µL and mixed gently by pipetting. Following a 30-minute incubation at 37°C, the cell suspension was centrifuged at 12,000 x g for 2 minutes to pellet cellular debris. The supernatant was aspirated, and approximately 492 µL of Lysis Buffer and 8 µL of 10 mg/mL RNase A was added to the pellet. The cells were resuspended by gentle mixing and incubated at 37°C for 30 minutes. RNase A is not strongly inhibited by SDS in the lysis buffer and still retains significant activity (Mendelsohn & Young, 1978). If samples should resist lysis after lysozyme incubation, a 5 minute incubation at 75 °C at the end of the 30 minute incubation with lysozyme will complete lysis. However, it is important not to extend heating at high temperatures for too long as it can denature DNA. Samples with sufficient cell concentrations should become viscous, but after incubation with RNase A should return to a more fluid-like state. If not, increase RNase A concentration or increase incubation times.

##### Protein & Debris Removal

Two-hundred and fifty (250) µL of 7.5 M ammonium acetate was added to the lysed cells to achieve a final concentration of 2.5 M. Samples were mixed well by pipetting and a massive white precipitate of aggregated protein, SDS, and cellular debris formed. Samples were then incubated on ice for 5 minutes to improve removal of bacteria-derived inhibitors (Sambrook & Russell, 2001, p. 1770), then centrifuged at 12,000 x g, 4°C, for 3 minutes. Vortexing was avoided to minimize DNA shearing (Sambrook & Russell, 2001, p. 303).

##### Selective DNA Precipitation

The supernatant was transferred to a new 1.5 mL microcentrifuge and a 1:1 volume of 100% room temperature isopropanol was added and mixed by 4-6 times of gentle inversion. A white, stringy precipitate of DNA formed at this step for most samples where gDNA quantity was sufficient to visualize. The samples were centrifuged at 12,000 x g, for 2 minutes, the supernatant was carefully aspirated and 500 µL of room temperature ethanol was added. After mixing by gentle inversion, the samples were centrifuged at 12,000 x g for 2 minutes. The supernatant was carefully aspirated and the pellet was allowed to air dry for 5-15 minutes at 37°C. The pellet was then rehydrated with 50 µL TE Storage Buffer. Double-stranded gDNA was quantified using Thermo Fisher QUBIT fluorometer, and a portion of gDNA samples were aliquoted to a new tube at a concentration of 1 ng/µL for subsequent PCR. Ethanol is superior to isopropanol at removing salts; however, when tube volume is limited, isopropanol requires only a 1:1 volume to precipitate DNA, while ethanol requires 2 volumes (Sambrook & Russell, 2001, p. 2010)

##### PCR Setup

All primer sequences used in this study are provided in Appendix 1. Samples were PCR amplified for two genes of different lengths to determine the efficiency of the method and effective removal of PCR inhibitors. The toxin B primers amplify a short region of the *tcdB* gene approximately 0.1 kb, and the *relC* primers amplify a 2.5 kb region surrounding the *relC* gene. Two master mixes were made following the protocol directions for Q5 High-Fidelity DNA polymerase from New England Biolabs (NEB) (“PCR Using Q5® High-Fidelity DNA Polymerase,” 2022) containing the following components: Master mix 1 (MM1) contained a 5x Q5 DNA polymerase buffer, 10 mM dNTPs, 10 µM *tdcB*_screenF, 10 µM *tcdB*_screenR, Q5 HF DNA polymerase, and NFW. Final concentrations of each component were matched to NEB recommendations (“PCR Using Q5® High-Fidelity DNA Polymerase,” 2022). The same setup was used for the second master mix (MM2) with primers RelC_KO_arm1_fwd and RelC_KO_arm2_rev.

Nine (9) µL of master mix plus 1 µL of 1 ng/µL gDNA from either R20291 or 630Δ*erm* was aliquoted to PCR tubes and briefly spun down before adding to the thermal cycler.

##### Thermal Cycler Conditions

The following settings were input into the instrument for amplification of *tcdB*: initial denaturation - 98°C for 30 seconds, denaturation - 98°C for 10 seconds, annealing - 63.1°C for 30 seconds, extension - 72°C for 4 seconds, final extension - 72°C for 2 minutes. Settings for the amplification of *relC* were as follows: initial denaturation - 98°C for 30 seconds, denaturation - 98°C for 10 seconds, annealing - 63.7°C for 30 seconds, extension - 72°C for 45 seconds, final extension - 72°C for 5 minutes.

##### Agarose Gel Composition and Conditions

A 0.8% agarose gel was made using 40 mL of TAE and 0.325 g of agarose, mixed and microwaved. Once slightly cooled, 4 µL of SYBR Safe was added and the gel was poured into a gel casting tray. After solidifying, 5 µL of sample which included 1 µL of 6x loading dye were loaded into each well. Three (3) µL of Lonza’s SimplyLoad Tandem DNA Ladder (Catalog #: 50333) was loaded into each row. Gels were run at 110 V for 30 minutes, then imaged on a Syngene U:GENIUS 3 gel imager.

## 3 RESULTS

### Polysaccharides contaminated DNA samples using current protocols and some manufacturer’s kits while CTAB resulted in DNA degradation

The hallmark of polysaccharide-derived PCR inhibition is the successful amplification of small amplicons while larger amplicons completely fail to amplify or do not amplify reliably (Pandey et al., 1996). Thus, the ability to prevent co-purification of polysaccharides using other methods and manufacturer’s kits was evaluated by testing for the presence of HMW intact gDNA via gel electrophoresis, then attempting to PCR amplify a small 0.1 kb fragment of the *tcdB* gene and a large 2.5 kb region surrounding the *relC* gene in *C. difficile* 630Δ*erm.* Representative images that highlight this persistent issue are provided in Figure 1.

**Figure 1.**
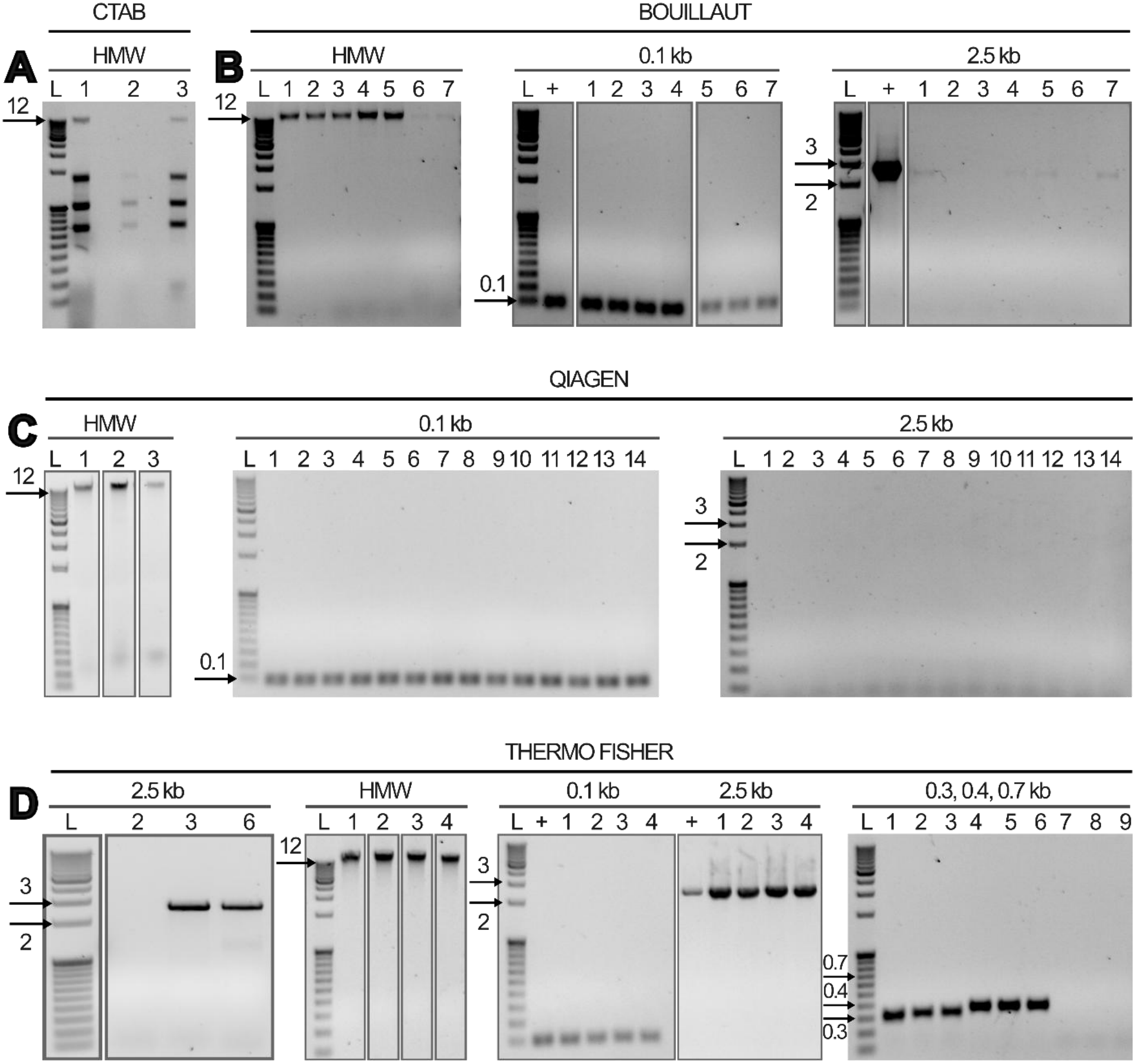
Representative agarose gels of HMW gDNA extracted using various kits and methods and subsequent PCR results. **(A)** Three gDNA extractions with Wilson’s (2001) CTAB method. **(B)** HMW gDNA in 7 different extraction using Bouillaut et al.’s (2011) method, followed by 0.1 kb and 2.5 kb PCR products for each of the 7 extractions seen in the far left panel. Control (+) = gDNA extracted with the Thermo Fisher kit. **(C)** Three HMW gDNA bands extracted with the Qiagen kit followed by 0.1 kb PCR products (middle panel), and 2.5 kb PCR products (far right panel) **(D)** Three extractions from Bouillaut et al. (2011) processed with the Thermo Fisher kit and PCR amplified for the 2.5 kb amplicon (far left panel). Single bands from 4 samples of HMW gDNA extracted with the Thermo Fisher Kit followed by 0.1 kb and 2.5 kb PCR amplification (3^rd^ panel from the left), and PCR targeting 0.337 kb (lanes 1-3), 0.377 kb (lanes 4-6), and 0.738 kb amplicons (lanes 6-9) performed in triplicate. Control (+) = gDNA extracted with QIAamp kit. L = SimplyLoad Lonza Tandem DNA ladder.

The CTAB-based bacterial gDNA extraction protocol (Wilson, 2001) was evaluated. However, this method yielded 0% success (n = 3) for intact HMW gDNA by consistently producing multiple bands across all extractions (Figure 1A), which is suggestive of incomplete endonuclease inactivation, and aligns with previous reports of degraded DNA from others (Das et al., 2024; Fang et al., 1992). The phenol/chloroform extraction protocol described by Bouillaut et al. (2011) was evaluated across seven independent extractions. Visual inspection via agarose gel electrophoresis showed HMW gDNA recovery in five of the preparations, while two additional preparations yielded only faint bands (far left panel of Figure 1B, lanes 6 & 7). Despite these yield variations, the middle panel of Figure 1B details that all seven extractions successfully amplified the short 0.1 kb target but amplification reliability dropped sharply for the large 2.5 kb amplicon, achieving only feint bands in 4 out of 7 attempts (far left panel of Figure 1B, lanes 1, 4, 5, & 7), further demonstrating that target size exacerbates the impact of residual inhibitors and extraction inconsistencies.

Initially, gDNA extracted using the QIAamp DNA Mini Kit (Qiagen; Cat. #51304), which asserts effective inhibitor removal across a broad sample spectrum, supported successful amplification of the 2.5 kb target. However, subsequent extraction attempts reliably amplified the 0.1 kb fragment but failed completely to amplify the large amplicon (Figure 1C) after storage at −20°C and at storage times ranging from 1 day to 1-2 years. Agarose gel analysis of the remaining four extractions confirmed the presence of a single HMW gDNA band in all samples, yet PCR achieved 100% success for the small 0.1 kb target and 0% successful amplification the 2.5 kb target.

Three Bouillaut extracts that failed to amplify the 2.5 kb target (far right panel of Figure 1B, lanes 2, 3, and 6) were subsequently processed with the Thermo Fisher Scientific GeneJET Genomic DNA Purification Kit (Cat. #K0721) as this kit demonstrated initial promise. Two out of the three samples were rescued and produced the 2.5 kb amplicon (far left panel of Figure 1D, lanes 3 & 6). The Thermo Fisher kit was then used for additional extractions but showed increasing unreliability for the 2.5 kb target. A single band of HMW gDNA from four representative samples is shown in Figure 1D, second panel from the left. All four reliably amplified the 0.1 kb *tcdB* fragment and initially amplified the 2.5 kb *relC* region (third panel from the left, Figure 1D); however, because amplification of the large fragment became unreliable, the size-dependent performance of this kit was further evaluated by attempting to amplify three progressively larger fragments in triplicate, each using the same gDNA template (∼0.3 kb (prp_arm1_fwd2 and rplU_2STOP_rev), 0.4 kb (rplU_2STOP_fwd and prp_arm1_rev2), and 0.7 kb (prp_arm2_fwd2 and prp_arm2_rev2)). Gel electrophoresis revealed successful amplification of the 0.3 kb and 0.4 kb targets (lanes 1–6), whereas the 0.7 kb target in lanes 7–9 were entirely absent (far right panel of Figure 1D).

Figure 2A summarizes the total number of gDNA extractions and PCR attempts performed with each method. All methods and kits apart from Wilson’s (2001) CTAB protocol achieved 100% success with the 0.1 kb *tcdB* fragment. Of the seven Bouillaut et al. (2011) extractions, successful amplification of the 2.5 kb target occurred in 33.3% of attempts (6/18). The Qiagen kit yielded 0% success for the 2.5 kb target (n = 37), while the Thermo Fisher kit produced the highest success rate, with 73% of reactions (16/22) amplifying the 2.5 kb amplicon across 14 templates.

**Figure 2.**
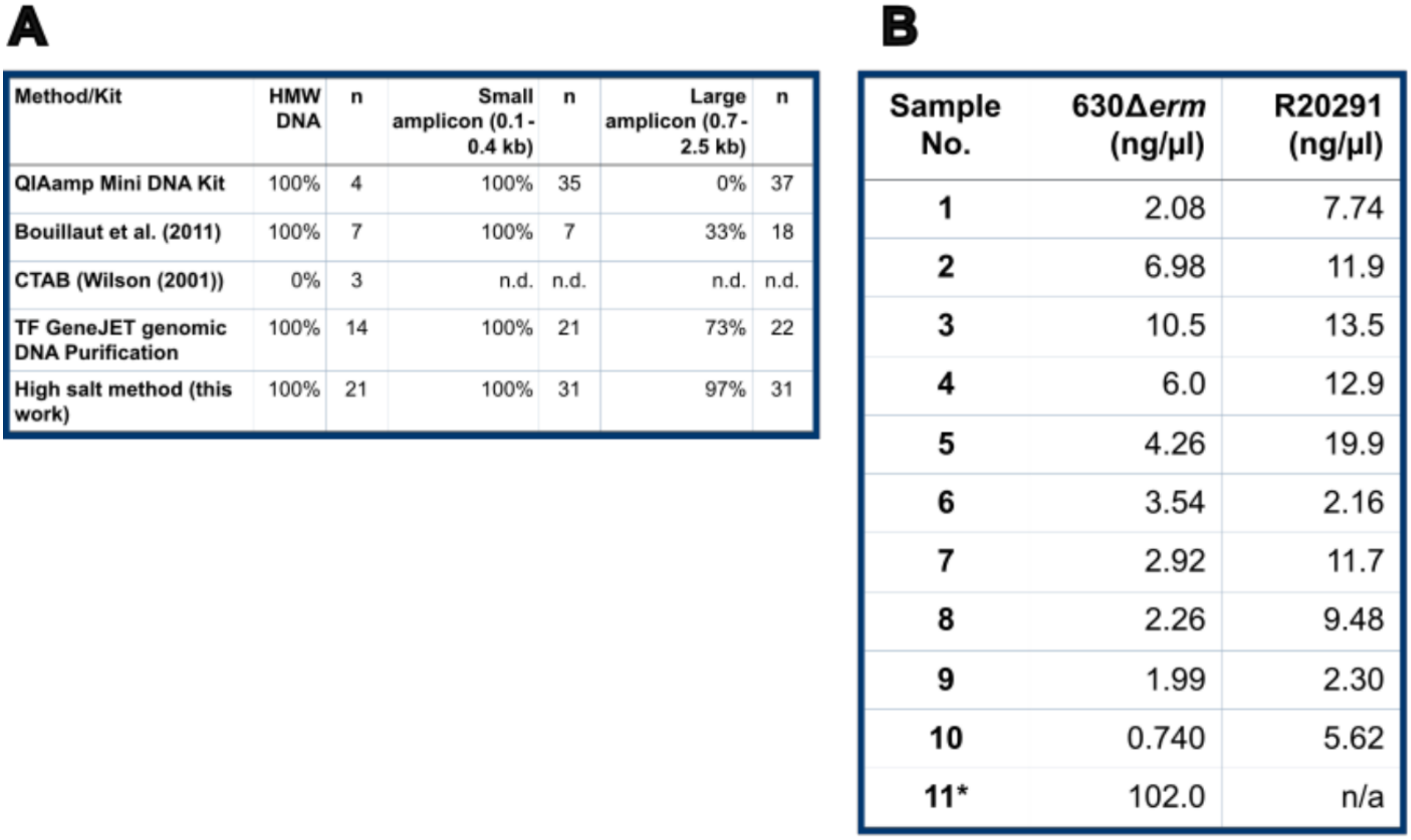
Summary of results from different kits and methods and gDNA quantities extracted with the high-salt method. **(A)** Percentage of samples yielding HMW DNA and successful amplification of small (0.1–0.4 kb) or large (0.7–2.5 kb) amplicons. Sample sizes are given in columns labelled ‘n’. **(B)** Qubit dsDNA yields from the high-salt method. All samples were extracted from 1 mL except sample 11* (10 mL).

### Genomic DNA extraction with high-salt yielded intact HMW gDNA and successfully removed polysaccharides, restoring large amplicon PCR

Data for the high-salt method developed in this work are incorporated into the summary matrix (Figure 2A) and visualized independently in Figures 3 and 4. Quantification of double-stranded DNA via Qubit Fluorometry following extraction from a 10-mL log-phase culture yielded a concentration of 102 ng/µL. Additional extractions performed using ten 1-mL log-phase culture aliquots yielded mean gDNA concentrations of 4.4 ng/µL for 630Δ*erm* and 9.7 ng/µL for R20291. Independent gDNA quantities for each sample are provided in Figure 2B. These variations in mean yield likely reflect slight differences in cell density (all samples were collected at OD_600_ ∼0.4 - 0.8).

**Figure 3.**
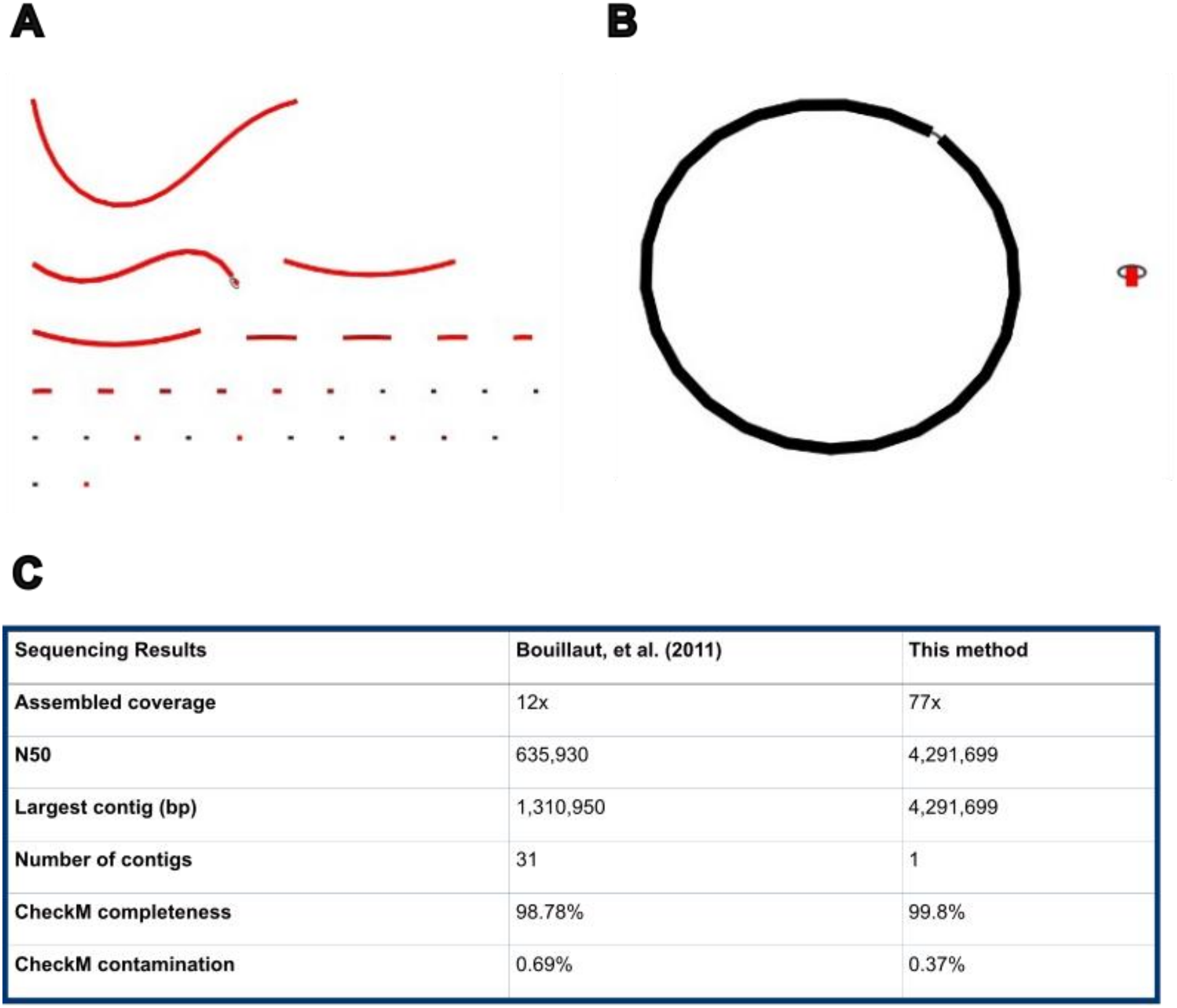
Oxford Nanopore Assembly results for gDNA extracted using two different methods. **(A)** Bandage plot of gDNA extracted by the Bouillaut et al. (2011) protocol, showing significant fragmentation. **(B)** Bandage plot of gDNA extracted by the high-salt method, showing a single large chromosomal contig and a small circular phage island. **(C)** Assembly quality metrics. Assembled coverage, Assembly N50, largest contig length, number of contigs, and CheckM completeness and contamination are shown for each method.

**Figure 4.**
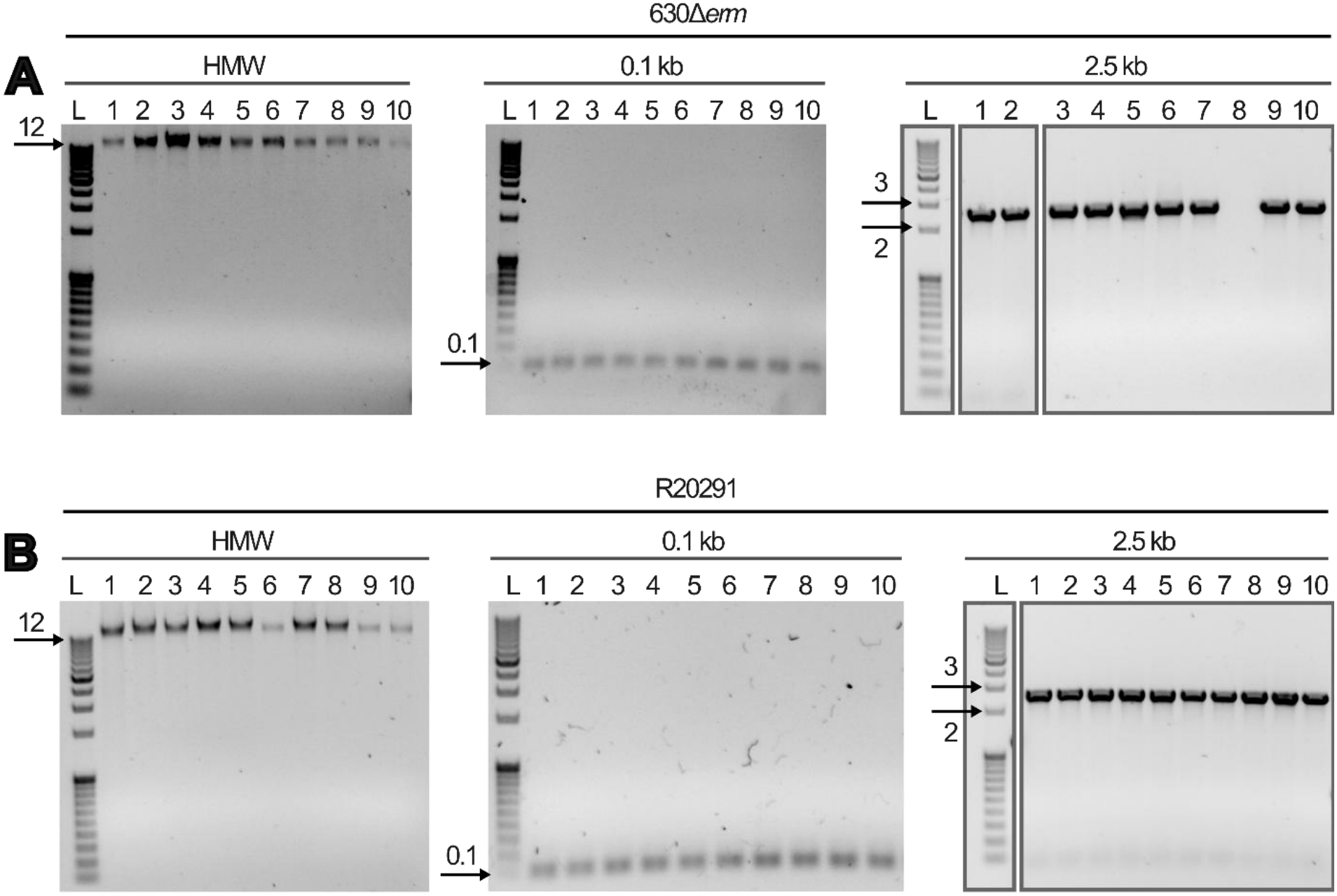
Validation of genomic DNA quality and performance using the optimized purification method on two C. difficile strains. **(A)** Agarose gel electrophoresis of HMW gDNA extracted with the developed protocol (lanes 1–10 for each strain). **(B)** Agarose gel showing successful PCR amplification of a small (∼0.1 kb) fragment of the *tcdB* gene (lanes 1–10). **(C)** Agarose gel showing successful amplification of a large (∼2.5 kb) genomic region surrounding the *relC* locus (lanes 1–10). L = Lonza SimplyLoad Tandem DNA Ladder. Assays performed on 630Δ*erm* and R20291.

To evaluate structural integrity, one sample of gDNA extracted using the Bouillaut et al. (2011) protocol, which incorporates a vortexing step known to cause mechanical DNA shearing (Sambrook & Russell, 2001, p. 303), was compared against gDNA extracted using the vortex-free high-salt method developed in this study, with both sets sequenced by the commercial service Plasmidsaurus on the long-read Oxford Nanopore platform. Bandage assembly graphs illustrate the fragmentation of the Bouillaut et al. (2011) extraction into 31 contigs (Figure 3A), contrasted with the high-salt extraction of a 630Δ*erm*Δ*relC* mutant strain made in this lab, which resolved into a single chromosomal contig and a 7.8 kb endogenous plasmid contig harboring prophage genes (GenBank Accession Number: **CP149761.1**) (Figure 3B). As detailed in Figure 3C, Bouillaut et al. (2011) sequencing results yielded an Assembly N50 of 635,930 bp, a largest contig of 1,310,950 bp, an assembled coverage of 12x, and CheckM completeness and contamination scores of 98.78% and 0.69%, respectively. In comparison, the vortex-free high-salt method achieved a single chromosomal contig with an Assembly N50 of 4,291,699 bp, an assembled coverage of 77x, and improved CheckM metrics of 99.8% completeness and 0.37% contamination.

The successful removal of polysaccharide inhibitors from gDNA extracted with the high-salt method was further evaluated by visualizing the presence of HMW gDNA on agarose gel (Figure 4A), and PCR amplification of both small and large gene targets. Ten 1 ml aliquots of log-phase culture from each of the 630Δ*erm* and R20291 strains were processed, yielding a total of 20 gDNA preparations. Figure 4A, left panel, shows HMW bands for all ten 630Δ*erm* samples, indicating successful gDNA extraction, while the middle panel shows successful amplification of the 0.1 kb *tcdB* gene fragment, and the right panel shows 9/10 successful amplifications of the 2.5 kb PCR product. Figure 4B, left panel, shows HMW bands for all ten R20291 samples, and produced 100% successful amplification of the 0.1 kb *tcdB* fragment (middle panel) and the 2.5 kb product (right panel).

## 4 DISCUSSION

The results of this study underscore the persistent limitations of both standard published protocols and commercial kits to adequately remove polysaccharides during gDNA extraction. Wilson’s (2001) CTAB-based approach was largely unsuccessful at the initial isolation step, yielding degraded gDNA unsuitable for PCR or cloning. This protocol relied on a low EDTA concentration, proteinase K to degrade endonucleases, omission of lysozyme, and phenol/chloroform extraction. Bouillaut et al. (2011), which used SDS instead of CTAB and sequential lysozyme plus proteinase K treatment before phenol/chloroform extraction, achieved a modestly higher success rate, yet polysaccharide carryover and DNA shearing remained issues.

Comparison of results reported by others (Das et al., 2024; Fang et al., 1992) suggests several reasons why the Wilson and Bouillaut protocols were insufficient. Wilson’s CTAB method, which is derived from and remains similar to Murray and Thompson’s CTAB method with the exception that Wilson includes SDS in addition to CTAB as well as proteinase K, likely performed poorly in Gram-positive organisms because of the low EDTA concentration and lysozyme omission. Higher concentrations of EDTA (> 20 mM) are recommended for DNase inhibition (Sambrook & Russell, 2001, p. 572), and demonstrated by Marmur (1961) who used 0.1 M EDTA to successfully inhibit DNases in several Gram-positives. The inefficient lysis of Gram-positives in the absence of lysozyme is also consistent with Marmur (1961) and more recent observations by Das et al. (2024) who found Wilson’s CTAB protocol worked on several *Streptococcus* strains only after an additional lysozyme incubation. Some of those *Streptococcus* strains still showed fragmentation with use of 1 mM EDTA, which lends evidence to earlier claims by Marmur and Sambrook regarding insufficient endonuclease inhibition with low EDTA concentrations. Similarly, Fang et al.,(1992) reported degraded DNA from plants after using Murray and Thompson’s CTAB method (10 mM EDTA and 1% β-mercaptoethanol) and obtained improved results with a protocol that used 50 mM EDTA instead (Dellaporta, 1985).

Bouillaut et al. (2011) also used a relatively low EDTA concentration and included vortexing. Its partial improvement over Wilson may reflect the inclusion of sucrose during lysozyme incubation, which has been shown to suppress release of endogenous nucleases (Neu & Heppel, 1965), together with a four-fold higher final concentration of proteinase K (400 µg/mL versus 100 µg/mL). Even with these modifications, the method did not eliminate polysaccharide contamination or consistently preserve the integrity of large DNA fragments.

Commercial silica-column kits exhibited similar limitations. Although the Qiagen kit initially produced one gDNA preparation that amplified the 2.5 kb target, all subsequent extractions failed to amplify the large amplicon despite visible HMW gDNA on agarose gels and consistent amplification of the 0.1 kb control fragment. Thermo Fisher’s GeneJET kit performed more reliably (73% amplification success for the 2.5 kb target), though its proprietary buffer chemistry obscures the basis for this improvement. Crucially, incomplete polysaccharide clearance leaves downstream PCR success sensitive to minor variations in operator technique and other uncontrolled factors, highlighting an unresolved bottleneck in *C. difficile* gDNA preparation.

The under-recognized nature of polysaccharide contamination in bacterial sciences, but not plant sciences, reflects a blind spot likely due to literature investigating cell wall-associated and capsular polysaccharides primarily as virulence factors rather than contaminants of nucleic acid preparations. Meanwhile, the demands of different eras and scientific disciplines may have contributed to the disconnect where the principle that high-salt and alcohol could fulfill all selective precipitation needs was established early, thereby making phenol/chloroform expendable. Originally, phenol and chloroform were introduced to sequester proteins and cellular debris into the organic phase after bacterial lysis during DNA extraction (Avery et al., 1944; Kirby & Cook, 1967; Marmur, 1961; Sevag et al., 1938). Importantly, Avery et al. (1944) established removal of polysaccharides *after* DNA was extracted with chloroform by exploiting DNA and polysaccharide solubility differences with salt and alcohol to ensure only DNA precipitated while polysaccharides remained in solution. Marmur (1961) continued this salt-based extraction technique for several Gram-positive species using saline citrate, acetate EDTA, and alcohol. It was not until much later that methods were developed which showed that cellular debris and proteins could also be salted out without using chloroform or phenol (Birnboim & Doly, 1979; Crouse & Amorese, 1987; Miller et al., 1988). However, Miller et al. (1988) worked with human eukaryotic cells where polysaccharide contamination was not a dominant concern, whereas Birnboim and Doly developed alkaline lysis which salts out proteins and cellular debris for plasmid extraction only. Their lysis step relies on sodium hydroxide, which is suitable for plasmids but irreversibly denatures gDNA, causing it to aggregate and co-precipitate out of solution along with proteins and cellular debris when sodium acetate is added. Crouse & Amorese likewise revealed that ammonium acetate can salt out proteins and debris, but they did not investigate its effects on polysaccharides.

The disconnect between these two principles was reinforced by Sambrook and Russell (2001) whose methods pull from important knowledge gained in earlier eras. The authors retained phenol/chloroform for deproteinization in most of their protocols while addressing polysaccharide interference in the context of purifying DNA from agarose gels, not bacteria, where ammonium acetate plus alcohol is the recommended solution. Around the same earlier era, Murray and Thompson (1980) popularized CTAB in the plant sciences because it sequestered proteins and polysaccharides together into the organic phase during chloroform/octanol extraction. This consolidation of two purification steps into one may have contributed to the gradual loss of the principle developed by Avery et al. (1944) regarding selective precipitation of DNA over polysaccharides. Nonetheless, evidence has existed since at least 1944 that one can selectively precipitate DNA away from polysaccharides with salt and alcohol, while evidence emerging in the late 1970’s and 1980’s showed that high salt alone is enough to selectively precipitate proteins and cellular debris from DNA.

The high-salt method presented here synthesized evidence across multiple sources to select EDTA at a sufficient concentration for endonuclease inhibition and combined the two evidence-backed principles using ammonium acetate and alcohol to achieve all selective precipitation needs. Effective nuclease inhibition was achieved with 50 mM EDTA alone, which eliminated the need for proteinase K incubation and subsequently shortened the protocol by approximately one hour relative to Bouillaut et al. (2011). Importantly, these results demonstrated that high-salt and alcohol are sufficient for selective removal of proteins, cellular debris, and polysaccharides while recovering gDNA, thereby eliminating the need for toxic phenol/chloroform. Across 21 independent extractions, the protocol consistently yielded unsmeared HMW gDNA, achieving 100% (31/31) amplification of the 0.1 kb *tcdB* control fragment and 97% (30/31) amplification of the 2.5 kb target. Against the historically well-documented background of using salt and alcohol to selectively separate DNA from polysaccharides, the single 2.5 kb failure likely reflects isolated handling error rather than a systematic limitation. Because salt-mediated fractionation exploits fundamental solubility differences between nucleic acids and a wide range of polysaccharides across both plants and bacteria, this protocol holds potential for broad application across other polysaccharide-rich organisms, either directly or with minor species-specific adjustments, offering a rapid, non-toxic, and cost-effective workflow for downstream applications such as long-amplicon cloning, PCR, and long-read sequencing.

## 5 CONCLUSION

This work highlighted the persistent polysaccharide contamination issue with current methods and some manufacturer’s kits, then described the development and validation of a cost-effective and non-toxic protocol to overcome polysaccharide co-purification in *C. difficile* when extracting gDNA that was grounded in principles established over the course of 60+ years. A potential limitation of the study is that several extractions performed with the Qiagen kit and the Bouillaut et al. (2011) method produced a single high-molecular-weight band on a conventional agarose gel, yet the one Bouillaut sample that was sequenced showed fragmentation. Standard agarose gels have limited resolving power for large DNA (typically reliable separation only up to ∼15–20 kb under the conditions used here), so fragmented DNA of sufficiently large size could co-migrate with truly intact DNA and separation between the two would not occur (Sambrook & Russell, 2001, p. 457-563). Additionally, if smaller degradation products are present at concentrations below the limit of detection for the methods used here, the integrity of HMW gDNA may remain difficult to assess. A HMW band therefore indicates that a substantial fraction of the DNA is larger than the gel’s resolution limit but does not by itself prove that the DNA is free of fragmentation into tens or hundreds of kilobases.

Therefore, failure of a large DNA fragment to amplify could be due to fragmented DNA or remaining polysaccharide contamination. In the present study, the single failure to amplify the 2.5 kb target occurred against a background of 30 successful amplifications. When taken together with the historical comparative evidence presented, these results suggest this single failure is more likely caused by isolated operator error. Nonetheless, without direct carbohydrate quantification or a method capable of distinguishing large size fragmentation, the slight possibility that residual polysaccharides remain or that partial DNA shearing exists cannot be entirely excluded.

For future work, a remaining interest is whether the lysozyme incubation step can be eliminated by solubilizing the thick peptidoglycan layer of Gram-positive cells. Relevant insights come from a small number of studies that have used ionic liquids (salts that are liquid at room temperature) to lyse bacteria (Hu et al., 2023; Kreuter et al., 2024; Martzy et al., 2019). Each study has strengths and limitations that leave room for further investigation. Kreuter et al. (2024) successfully lysed several bacteria with [C_2_mim][OAc] (1-ethyl-3-methylimidazolium acetate) but assessed only Gram-negative species and did not evaluate DNA integrity or residual polysaccharide inhibitors after extraction. Hu et al. (2023) disrupted the cell membranes of Gram-positive *Staphylococcus aureus* with [C_12_mim][Cl], yet their focus was antimicrobial activity rather than genomic DNA recovery. Martzy et al. (2019) lysed both Gram-positive and Gram-negative species with a range of ionic liquids, identifying [C_2_mim][OAc] and [Cho][Hex] (choline hexanoate) as most effective; however, extraction efficiency was assessed solely by qPCR of short amplicons (∼75–250 bp). qPCR requires short amplicons (∼75-250 bp) (Chen et al., 2023) which cannot confirm the presence of intact HMW genomic DNA and is not a reliable indicator of polysaccharide contamination.

These results demonstrate that Gram-positive bacterial lysis with ionic liquids is feasible. With further optimization of cation–anion combinations, potential inclusion of envelope-weakening agents such as EDTA or SDS, and direct assessment of DNA integrity and polysaccharide removal, the approach could potentially yield polysaccharide-free, intact HMW gDNA and thereby eliminate the need for lysozyme incubation.

## AUTHOR CONTRIBUTIONS

**Beth Bennett**: Conceptualization (lead); formal analysis (lead); investigation (lead); methodology (lead); validation (lead); visualization (lead); writing - original draft (lead); writing - review and editing (lead).

## ACKNOWLEDGEMENTS

This work was supported in part by NIH 1 R15 A156650-01 and NIH 1 R21 AI166327-02. The author thanks Erin B. Purcell for acquisition of funding and material support.

## ETHICS STATEMENT

None required.

## APPENDIX 1

**Table 1.**
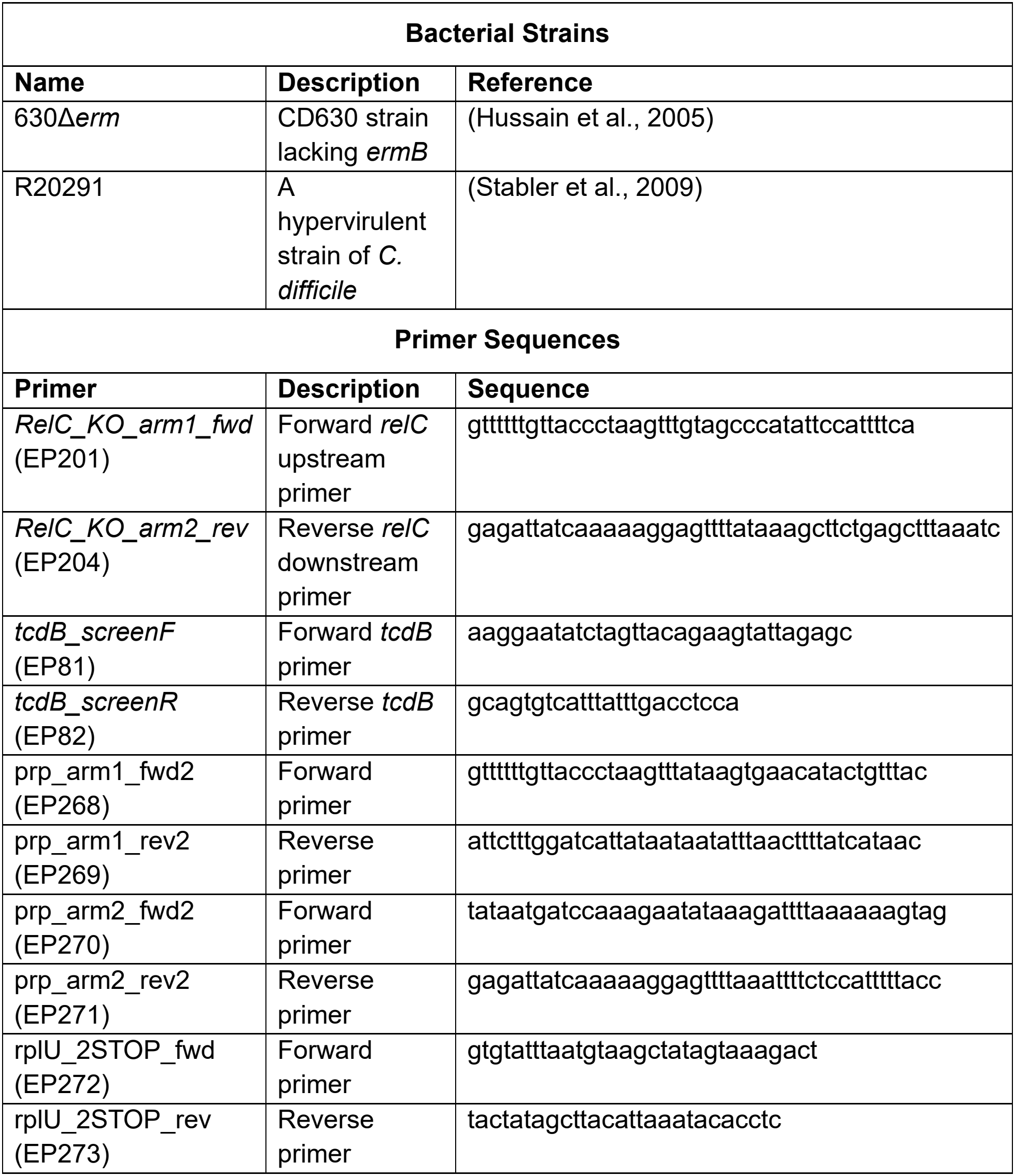
Primers used in this project to amplify a large 2.5 kb region around the *relC* gene, and a small 0.1 kb fragment of the *tcdB* gene.

